# Adrenal prolactin signaling regulates sex-specific endocrine and behavioral responses to stress in mice

**DOI:** 10.64898/2026.12.07.771901

**Authors:** Carmen Ruggiero, Valeria Buzzelli, Margaux Richter, Melania Di Trapano, Fabrizio Ascone, Nelly Durand, May Fayad, Agnès O. Martin, Vincent Goffin, Bonald C. Figueiredo, Sheerazed Boulkroun, Maria-Christina Zennaro, David R. Grattan, Viviana Trezza, Enzo Lalli

## Abstract

Sex differences in adrenal physiology influence endocrine homeostasis and susceptibility to stress-related disorders, yet the mechanisms underlying these differences remain poorly understood. Here we show that prolactin receptor (PRLR) signaling in the adrenal cortex is a key determinant of adrenal sexual dimorphism and stress adaptation. Conditional deletion of *Prlr* in steroidogenic cells selectively reduced adrenal size in female mice without altering cortical architecture or steroidogenic gene expression, revealing a trophic role for prolactin (PRL) in the adult adrenal gland. Adrenal PRLR signaling sustained female-biased STAT5 activation, cholesterol utilization and steroidogenic capacity. Functionally, loss of adrenal PRLR attenuated glucocorticoid responses to acute restraint stress despite preserved ACTH secretion, demonstrating that PRL enhances adrenal responsiveness downstream of pituitary activation. Adrenal PRLR deficiency also altered behavioral responses to chronic stress, particularly anxiety-like and stress-coping behaviors. Together, these findings identify the adrenal cortex as a direct physiological target of PRL and uncover a previously unrecognized endocrine mechanism influencing the sex-specific response to stress, providing new insight into the molecular basis of sex differences in stress physiology.

## Introduction

Because of the pleiotropic effects of the hormones it produces, the adrenal gland plays a pivotal role in the organism response to stress (intended as any stimulation which can perturb homeostasis), under the control of neural and endocrine signals. It is increasingly being recognized that the response to stress has different features in the two sexes across the lifespan (1), impacting the hypothalamic-pituitary-adrenal (HPA) axis at different levels. In mice, females have higher adrenal weight, plasma adrenocorticotropic hormone (ACTH), corticosterone and aldosterone levels than males (2, 3). The X-zone, which lies in the innermost portion of the mouse adrenal cortex but is absent in humans, displays remarkable sexually dimorphic dynamics, undergoing regression at puberty in males and during the first pregnancy in females (4). Conversely, no equivalent of the human androgen-producing *zona reticularis* is present in the mouse. The adult mouse adrenal cortex undergoes continuous tissue renewal in a sexually dimorphic manner, with higher proliferation rates in females (5). Sex-related phenotypic differences in adrenal morphology, function and plasticity are present in several mouse mutant models and most adrenal disorders in humans have higher prevalence in women (3).

Our previous studies have revealed the key role of signaling by the pituitary hormone prolactin (PRL) in the establishment of the sexually dimorphic adrenal phenotype in mice. We have shown that *Prlr* (encoding the PRL receptor [PRLR]) belongs to a restricted subset of genes that are expressed in a sexually dimorphic manner in the adult mouse adrenal gland (6, 7), where only the cortex expresses *Prlr* (8). The sexually dimorphic expression of PRLR is conserved in human and rat adrenal. Remarkably, adrenal weight was significantly reduced in female mice with constitutive inactivation of *Prlr*, while no difference was observed in males (7). These data are consistent with the emerging scenario of PRL signaling being involved in shaping sexual dimorphism of several pathophysiological events and responses (*e.g.* pain perception, sensitivity to migraine, response to liver injury) (reviewed in 3).

To investigate the specific role of adrenal PRL signaling in the response to stress, we have now generated a new mouse model with adrenal cortex-specific inactivation of *Prlr* (*Prlr* AdrKO). Those animals display female-specific reduction of adrenal weight, similar to that seen in total body *Prlr*-deficient mice (7), reduced production of corticosterone after restraint stress and aberrant behavioral responses to chronic social stress, assessed using a sex-tailored protocol. These data show that adrenal PRL signaling has a pivotal role in modulating response to stress in a sex-dependent manner.

## Results

### Tissue-specific inactivation of PRLR in the mouse adrenal cortex

To produce mice with adrenal cortex-specific inactivation of the PRLR we crossed *Cyp11b2*-Cre mice (9) with mice bearing a conditional *Prlr* allele (*Prlr fl/fl*) (10). In those animals, Cre-driven recombination is activated in cells of the adrenal *zona glomerulosa* (ZG), which express *Cyp11b2*. An important advantage of this driver is that the Cre recombinase fused to eGFP is inserted in the 3’UTR of *Cyp11b2* after an IRES, thus leaving the coding region of aldosterone synthase intact and aldosterone levels normal even in animals homozygote for *Cyp11b2*-Cre (9). ZG cells then migrate centripetally in the adrenal cortex to become *zona fasciculata* (ZF) cells (9, 11), so that by 7-9 weeks of age recombination of a reporter allele is achieved in about 80% of adrenocortical cells (9). No leakage in Cre expression was reported in tissues other than the adrenal cortex (9). We confirmed adrenal-specific expression of the Cre mRNA and transgene-derived eGFP in both male and female *Prlr* AdrKO animals (Fig. 1A, B). As measured by RT-qPCR, *Prlr* mRNA expression was decreased by about 75% both in male and female *Prlr* AdrKO adrenal glands, while, as expected, its expression was not altered in liver (Fig. 1C) nor in other tissues (Suppl. Fig. S1). RNAscope showed that *Prlr* mRNA in the adrenal gland of adult mice was distributed throughout the cortex in *Prlr fl/fl* females while it was mainly expressed in the ZG in males (Fig. 1D, left panels), consistently with the lower levels of *Prlr* expression in males compared to females (Fig. 1C). *Prlr* mRNA expression was drastically reduced in the adrenal cortex of both male and female *Prlr* AdrKO animals (Fig. 1D, right panels).

**Figure 1.**
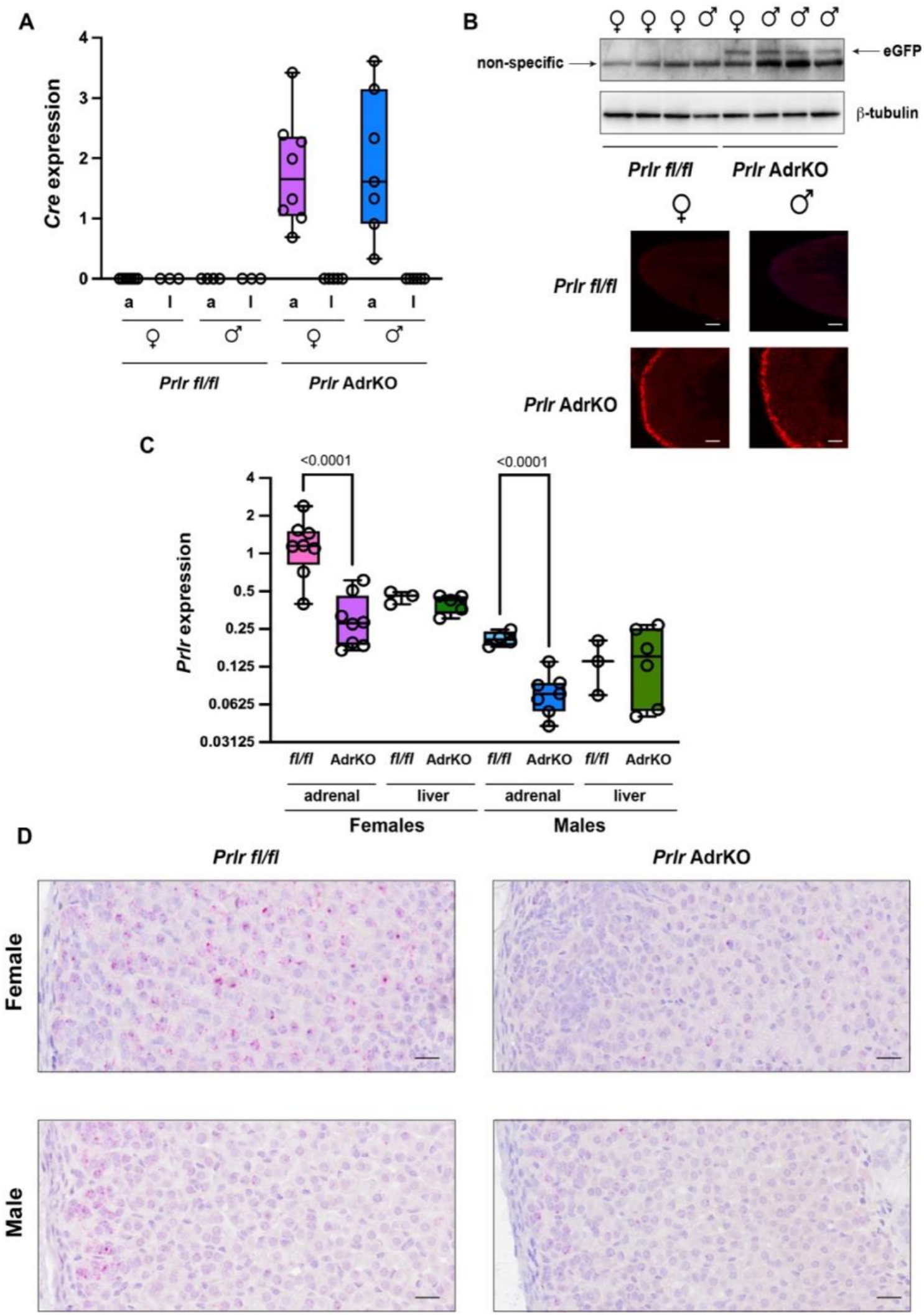
Conditional inactivation of *Prlr* expression in the mouse adrenal cortex. **(A)** RT-qPCR to measure Cre mRNA expression in the adrenal gland (a) and liver (l) of female and male 8-week-old *Prlr fl/fl* and *Prlr* AdrKO mice. *n*=3-8 per group. **(B)** Top: GFP expression detected by Western blot in adrenal gland lysates of male and female *Prlr* AdrKO mice. Only a non-specific band is present in *Prlr fl/fl* adrenals. β-tubulin is shown as loading control. Bottom: GFP detected by immunofluorescence in the adrenal ZG of *Prlr* AdrKO mice of both sexes. No signal is detectable in the adrenal gland of *Prlr fl/fl* mice. Scale bar, 100 μm. **(C)** *Prlr* expression levels measured by RT-qPCR in adrenal glands and livers of female and male *Prlr* AdrKO mice as compared to *Prlr fl/fl* animals. *n*=3-8 per group, REST analysis. Females, adrenal gland: expression in *Prlr* AdrKO 0.249 of *Prlr fl/fl,* standard error 0.131-0.492, 95% C.I. 0.079 -1.034, p<0.0001. Females, liver: expression in *Prlr* AdrKO 0.853 of *Prlr fl/fl,* standard error 0.513-1.332, 95% C.I. 0.343-2.091, p=0.376. Males, adrenal gland: expression in *Prlr* AdrKO 0.258 of *Prlr fl/fl,* standard error 0.137-0.443, 95% C.I. 0.059-0.601, p<0.0001. Males, liver: expression in *Prlr* AdrKO 0.850 of *Prlr fl/fl,* standard error 0.398-1.492, 95% C.I. 0.317-3.078, p=0.504. **(D)** RNAscope visualization of *Prlr* expression in the adrenal cortex of female and male *Prlr fl/fl* and *Prlr* AdrKO mice. While *Prlr* is expressed throughout the cortex in female *Prlr fl/fl* mice, in male *Prlr fl/fl* animals it is expressed mainly in the ZG. Scale bar, 50 μm.

### Adrenal gland weight is significantly reduced in female, but not in male, Prlr AdrKO mice

Adrenal glands from female mice (both *Prlr fl/fl* and *Prlr* AdrKO) have a significantly increased weight compared to males (2) (Fig. 2A). Consistently with the results obtained in constitutive *Prlr* -/- mice (7), two-way ANOVA revealed a highly significant effect of sex (F(1,127)=217.12, p<0.0001), a significant effect of genotype (F(1,127)=9.959, p=0.002), and a significant sex x genotype interaction (F(1,127)=4.865, p=0.0292) for adrenal gland weight. Tukey post hoc multiple-comparison analysis demonstrated a significant difference between female *Prlr fl/fl* and *Prlr* AdrKO adrenals (p=0.0001), whereas no significant difference was observed between male *Prlr fl/fl* and *Prlr* AdrKO adrenals (p=0.5171). These findings indicate a female-specific effect of the *Prlr* AdrKO on adrenal gland weight. Overall, adrenal glands from *Prlr* AdrKO females weighted about 10% less than glands from *Prlr fl/fl* females (0.42±0.04 *vs*. 0.37±0.07 mg/g body weight; p=0.0004, Mann-Whitney test).

**Figure 2.**
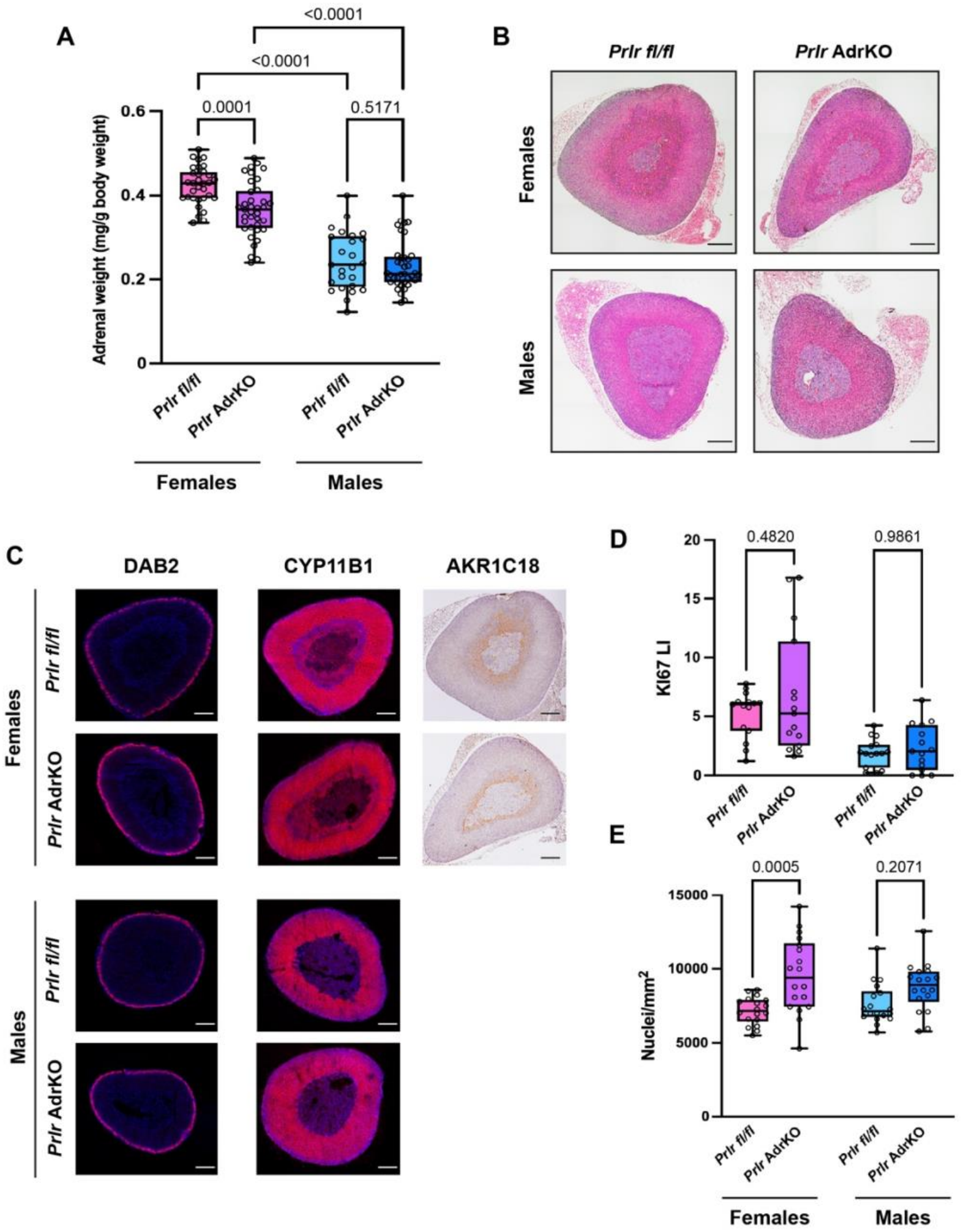
Adrenal gland weight is significantly decreased in female, but not male, *Prlr* AdrKO mice. **(A)** Adrenal gland weight (normalized by body weight) in female and male *Prlr fl/fl* and *Prlr* AdrKO mice. *n*=25-37 per group, 2-way ANOVA. Significant effects of sex and genotype were observed (F(1,127)=217.2, p<0.0001; F(1,127)=9.959, p=0.002, respectively); sex × genotype interaction (F(1,127)=4.865, p=0.0292). Tukey post hoc multiple comparison significance values are indicated. **(B)** Hematoxylin-eosin staining of adrenal glands from female and male *Prlr fl/fl* and *Prlr* AdrKO mice. Scale bar, 400 μm. **(C)** From left to right: IHC for DAB2, CYP11B1 and AKR1C18 in adrenal glands from *Prlr fl/fl* and *Prlr* AdrKO animals. Scale bar, 250 μm. **(D)** Ki67 labeling index in adrenal gland sections of female and male *Prlr fl/fl* and *Prlr* AdrKO mice. *n*=18 from 3 animals for each genotype, 2-way ANOVA. Significant effects of genotype were observed (F(1,56)=24.89, p<0.0001). **(E)** Nuclear density measurement in adrenal gland sections of female and male *Prlr fl/fl* and *Prlr* AdrKO mice. *n*=18 from 3 animals for each genotype, 2-way ANOVA. Significant effects of genotype were observed (F(1,68)=18.91, p<0.0001). Tukey post hoc multiple comparison significance values are indicated.

The conditional inactivation of *Prlr* had no detectable impact on adrenal gland structure (Fig. 2B) and zonation, as shown by DAB2 (ZG) and CYP11B1 (ZF) marker staining, nor on X-zone presence in females, as assessed by AKR1C18 staining (Fig. 2C). Also, there was no significant difference in the numbers of adrenocortical proliferating cells measured by Ki67 staining between *Prlr fl/fl* and *Prlr* AdrKO of both sexes (Fig. 2D). In contrast, nuclear density was significantly increased in adrenal sections from *Prlr* female, but not male, AdrKO mice compared to sex-matched *Prlr fl/fl* animals (Fig. 2E). These data suggest that adrenal spongiocytes have reduced size in female *Prlr* AdrKO adrenals, consistently with data from constitutive *Prlr* -/- animals (7).

### PRL signaling is downregulated in a sexually dimorphic fashion in the adrenal gland of Prlr AdrKO mice

Binding of PRL to its membrane receptor leads to rapid tyrosine phosphorylation of the STAT5 transcription factor and its nuclear translocation to regulate target gene expression (12). In a number of tissues, PRL also activates ERK1/2 phosphorylation (12). We then investigated the impact of *Prlr* inactivation in the adrenal cortex on signaling pathways downstream of the PRLR.

STAT5 expression was similar irrespective of gender and genotype (Fig. 3A). In contrast, STAT5 phosphorylation was prominent in the female mouse adrenal gland, compared to male (Fig. 3A, B). These data are consistent with our previous finding of sexually dimorphic PRL target genes expression, with upregulation in females compared to males (7). STAT5 phosphorylation was significantly decreased in the adrenal glands of *Prlr* AdrKO female mice compared to *Prlr fl/fl,* while no significant difference existed between the overall low STAT5 phosphorylation levels in the adrenal glands of male *Prlr* AdrKO and *Prlr fl/fl* animals (Fig. 3A, B). In contrast, phosphorylation levels of adrenal ERK1/2 were higher in male than in female *Prlr fl/fl,* but for each sex there was no change associated to the animals’ genotype (Fig. 3A, B).

**Figure 3.**
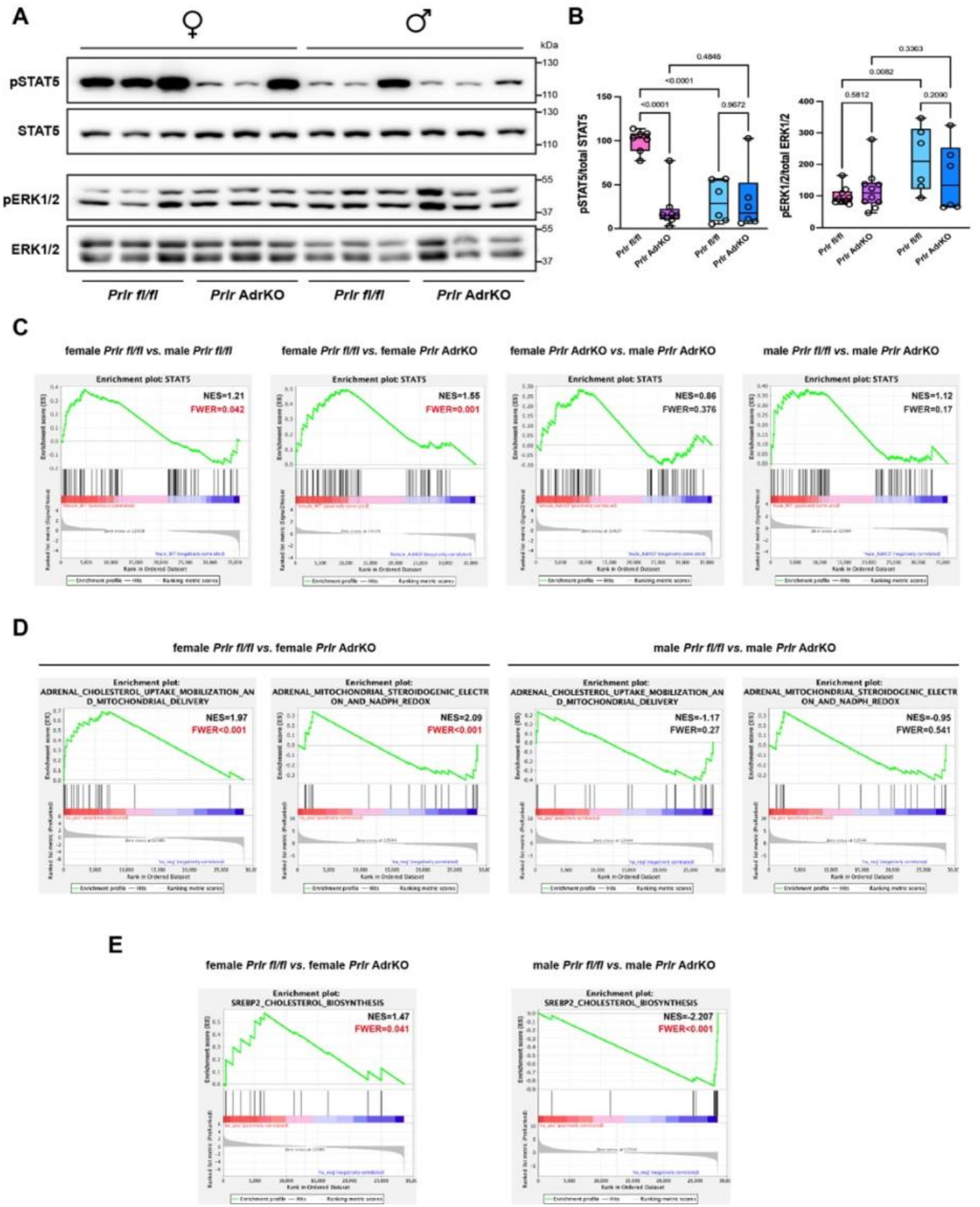
Adrenal PRL signaling and cholesterol handling in *Prlr* AdrKO mice. **(A)** Representative Western blot showing phosphorylation of STAT5 and ERK1/2 in the adrenal gland of female and male *Prlr fl/fl* and *Prlr* AdrKO mice. Total STAT5 and ERK1/2 are also shown. **(B)** Quantification of pSTAT5 (top) and pERK1/2 (bottom) levels in the adrenal glands of female and male *Prlr fl/fl* and *Prlr* AdrKO mice*. n*=6-10 per group, 2-way ANOVA. For pSTAT5, significant effects of sex and genotype were observed (F(1,23)=9.510, p=0.0052; F(1,23)=16.09, p=0.0005, respectively); sex × genotype interaction (F(1,23)=16.59, p=0.0005). For pERK1/2, only a significant effect for sex was observed (F(1,27)=7.425, p=0.0111). Tukey post hoc multiple comparison significance values are indicated. **(C)** GSEA analysis of STAT5 target genes in adrenal glands from (left to right): female *vs.* male *Prlr fl/fl*; female *Prlr fl/fl vs.* female *Prlr* AdrKO; female *vs.* male *Prlr* AdrKO; male *Prlr fl/fl vs.* male *Prlr* AdrKO. Family-Wise Error Rate (FWER) significance levels are indicated for each graph. **(D)** GSEA analysis of genes involved in cholesterol uptake, mobilization and mitochondrial delivery and genes involved in mitochondrial electron transfer/NADPH redox in adrenal glands from female *Prlr fl/fl vs.* female *Prlr* AdrKO (left) and male *Prlr fl/fl vs.* male *Prlr* AdrKO (right). Family-Wise Error Rate (FWER) significance levels are indicated for each graph. **(E)** GSEA analysis of SREBP2 target genes involved in cholesterol biosynthesi in adrenal glands from female *Prlr fl/fl vs.* female *Prlr* AdrKO (left) and male *Prlr fl/fl vs.* male *Prlr* AdrKO (right). Family-Wise Error Rate (FWER) significance levels are indicated for each graph.

In agreement with STAT5 phosphorylation status, expression of STAT5 target genes was significantly increased in the adrenal glands of female *Prlr fl/fl* animals compared to *Prlr fl/fl* males and to female *Prlr* AdrKO (Fig. 3C). Conversely, the levels of STAT5 target gene expression were not significantly different between female and male *Prlr* AdrKO adrenals. These data strongly suggest that PRL signaling mediates the sex-specific increase in phosphorylation of STAT5 in females. Furthermore, no significant enrichment in the expression of those genes was present in the adrenal glands of male *Prlr fl/fl* animals compared to male *Prlr* AdrKO (Fig. 3C).

### Loss of PRLR signalling in the female adrenal glands diminishes their cholesterol supply and electron transfer capacities

Adrenal expression of genes involved in ACTH sensing and cAMP effectors as well as those encoding steroidogenic enzymes was not altered in *Prlr* AdrKO mice of both sexes (Suppl. Fig. S2). In contrast, genes involved in cholesterol uptake and mitochondrial electron transfer/NADPH redox were significantly downregulated in the adrenal glands of female, but not male, *Prlr* AdrKO mice (Fig. 3D). In addition, the *de novo* cholesterol synthesis program coordinated by SREBP2 was strongly upregulated in male, but not female, *Prlr* AdrKO adrenal glands (Fig. 3E). These findings indicate that *Prlr* deletion causes sex-specific alterations of adrenal cholesterol homeostasis, potentially affecting steroidogenic substrate availability through distinct mechanisms in females and males.

### Response to acute stress is attenuated in Prlr AdrKO mice

Consistent with previous findings (13), acute restraint stress induced a strong increase of circulating corticosterone levels in *Prlr fl/fl* mice. This effect was more prominent in female animals compared with males (Fig. 4A). Three-way ANOVA revealed significant main effects of sex (F(1, 61)=7.919, p=0.0066), genotype (F(1, 61)=10.78, p=0.0017) and stress (F(1, 61)=66.08, p<0.0001), as well as significant sex x stress (F(1, 61)=4.064, p=0.0482) and genotype x stress (F(1, 61)=5.105, p=0.0274) interactions. The absence of a significant three-way interaction suggests that adrenal PRLR deletion reduces stress-induced corticosterone secretion in a similar manner in both sexes. Remarkably, corticosterone response to restraint stress was significantly blunted in female *Prlr* AdrKO mice compared to *Prlr fl/fl* females (p=0.0197), while its increase after acute stress did not reach statistical significance in male *Prlr* AdrKO mice compared to unstressed *Prlr* AdrKO males (Fig. 4A).

**Figure 4.**
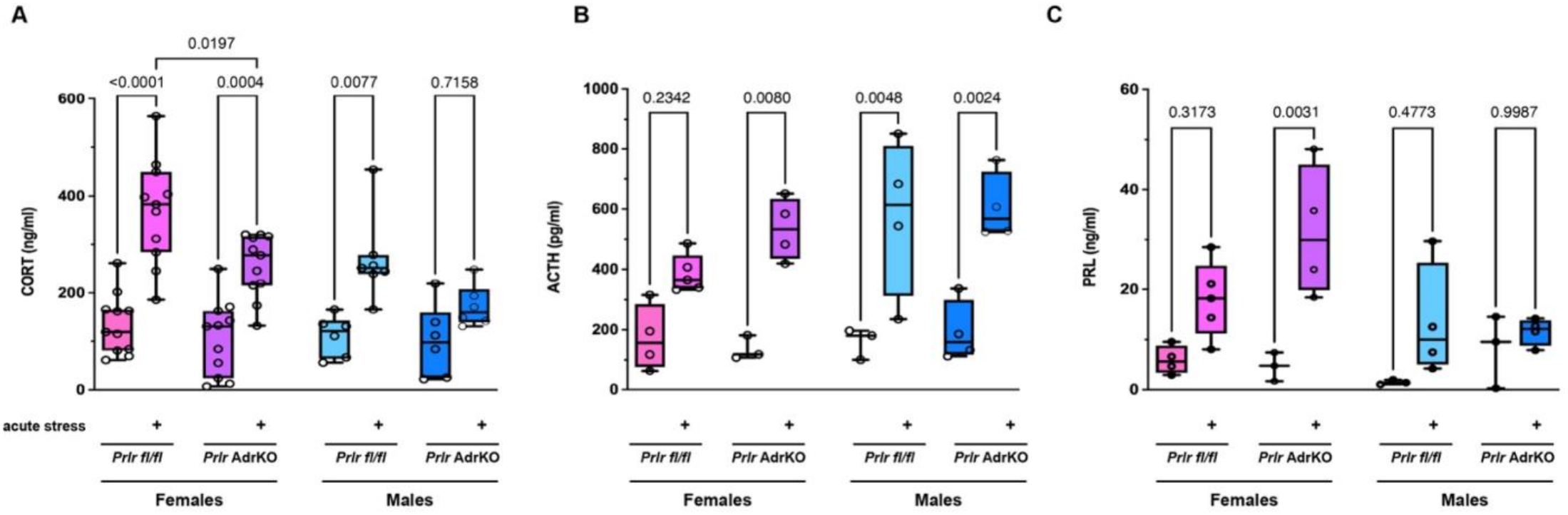
Blunted adrenal response to acute stress in *Prlr* AdrKO mice. **(A)** Plasma corticosterone levels 30 min after restraint stress in *Prlr fl/fl* and *Prlr* AdrKO mice of both sexes. *n*=6-11 per group, 3-way ANOVA. **(B)** Plasma ACTH levels 15 min after restraint stress in *Prlr fl/fl* and *Prlr* AdrKO mice of both sexes. *n*=3-5 per group, 3-way ANOVA. **(C)** Plasma PRL levels 15 min after restraint stress in *Prlr fl/fl* and *Prlr* AdrKO mice of both sexes. *n*=3-5 per group, 3-way ANOVA. In all panels Tukey post hoc multiple comparison significance values are indicated.

Conversely, three-way ANOVA showed a significant effect of restraint stress on ACTH plasma levels (F(1, 23)=62.10, p<0.0001), without significant sex and genotype effect or sex × stress, sex x genotype, genotype × stress, sex × genotype × stress interactions (Fig. 4B). Similarly, restraint stress had a significant effect on PRL plasma levels (F(1, 22)=22.79, p<0.0001) as well as sex (F(1, 22)=5.014, p<0.0356), without significant genotype effect or sex × stress, sex x genotype, genotype × stress, sex × genotype × stress interactions (Fig. 4C).

These data suggest that adrenal *Prlr* deletion blunts the corticosterone response to acute restraint stress, particularly in females, highlighting a direct role for adrenal PRLR signaling in stress-induced glucocorticoid production.

### Prlr AdrKO mice show altered responses to chronic stress

To investigate the impact of chronic stress on behavioral responses in *Prlr* AdrKO mice of both sexes, we used a sex-specific chronic stress protocol. Briefly, females were subject to a social crowding stress protocol, whereas male mice underwent chronic social defeat stress, as previously described (14, 15). Both stress paradigms were conducted for 15 consecutive days (Fig. 5A). A battery of behavioral tests was then performed to evaluate anxiety-like behavior (elevated plus maze), stress-coping/depression-like behavior (forced swimming test), recognition memory (novel object recognition test), locomotor activity (open field) and hedonic state (sucrose preference test) in those animals.

**Figure 5.**
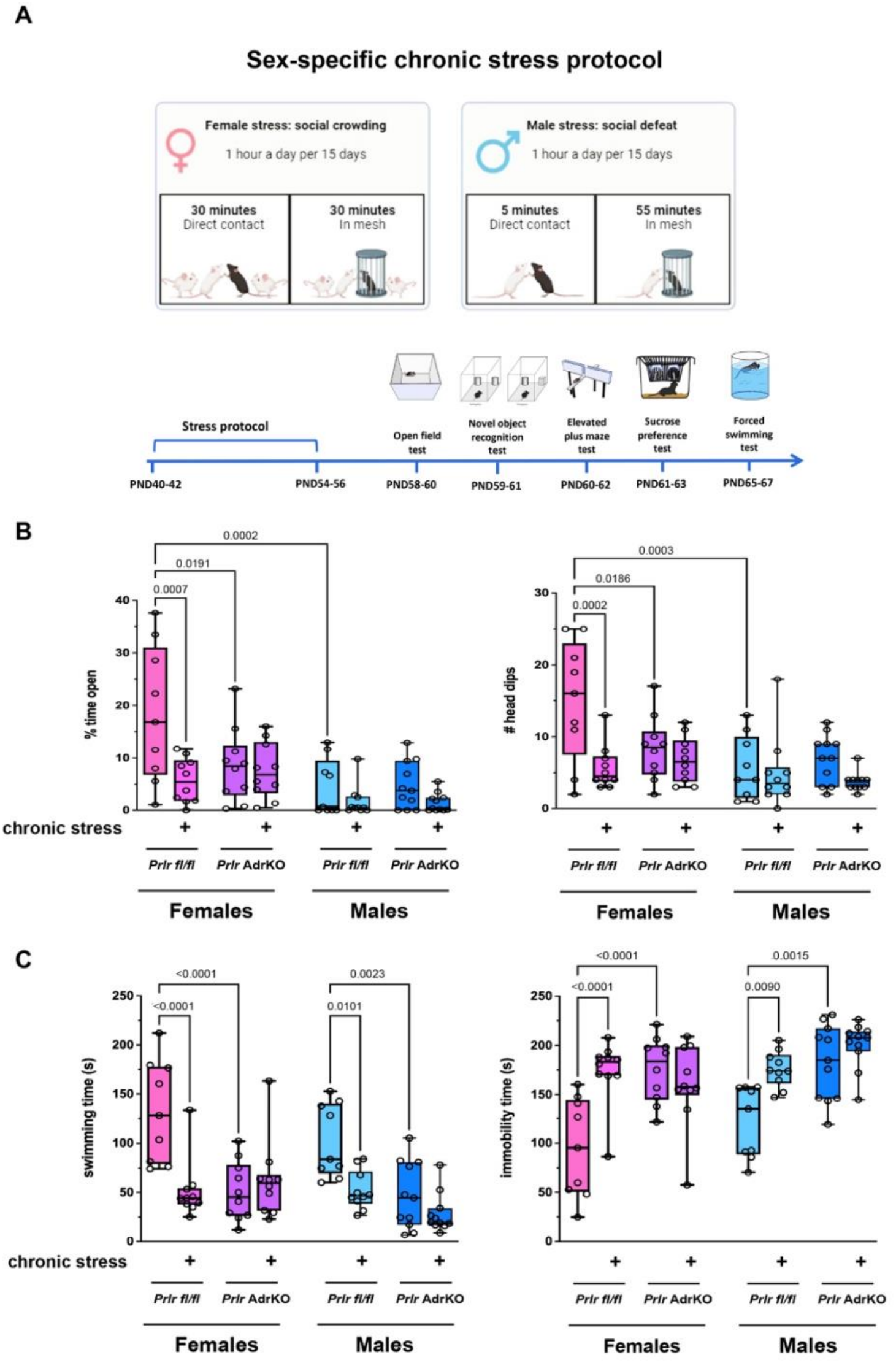
Behavioral alterations after sex-specific chronic stress in *Prlr* AdrKO mice. **(A)** Schematic of the sex-specific chronic stress protocol. PND, postnatal day. **(B)** Elevated plus maze: (left) percentage of time spent in the open arms of the maze; (right) number of head dips. *n*=9-11 per group, 3-way ANOVA. **(C)** Forced swimming test: (left) swimming time; (right) immobility time. *n*=9-11 per group, 3-way ANOVA. In panels B and C Tukey post hoc multiple comparison significance values are indicated.

The ***elevated plus maze*** (EPM) (Fig. 5B) was used to assess anxiety-related exploratory behavior and risk assessment in mice. The *percentage of time spent in the open arms* provides an indication of willingness to explore exposed, potentially threatening areas, while head dipping and stretch-attend postures provide additional information on exploratory behavior and risk assessment. Three-way ANOVA revealed significant effects of sex (F(1,71)=27.05, p<0.0001) and chronic stress (F(1,71)=13.49, p=0.0005) on open-arm exploration, together with significant genotype × stress (F(1,71)=4.640, p=0.0346) and sex × genotype × stress (F(1,71)=4.190, p=0.0444) interactions. Post hoc analysis showed that control female *Prlr fl/fl* mice spent significantly more time in the open arms than chronically stressed female *Prlr fl/fl* mice (p=0.0007), unstressed female *Prlr* AdrKO mice (p=0.0191), and control male *Prlr fl/fl* mice (p = 0.0002) (Fig. 5B). These findings suggest that *Prlr* deletion in the adrenal cortex alters anxiety-related exploratory behavior in females, partly reproducing the behavioral changes associated with chronic stress. Although open-arm exploration was affected, only sex (F(1,71)=12.05, p=0.0009) and previous exposure to chronic stress (F(1,71)=8.785, p=0.0041) had significant main effects on the *percentage of open-arm entries*, suggesting that the observed phenotype was more evident in the duration of exploration than in the relative frequency of entries (Suppl. Fig. S3). Risk-assessment behavior was also influenced by sex and stress. *Stretch-attend posture* (SAP) frequency showed a significant main effect of stress (F(1,71)=15.56, p=0.0002) and sex F(1,71)=4.095, p=0.0468), as well as a significant sex × stress interaction (F(1,71)=5.062, p=0.0276). In particular, chronically stressed female *Prlr* AdrKO mice displayed more SAPs than their unstressed knockout counterparts (p=0.0493), suggesting that chronic stress enhances risk-assessment behavior in females lacking adrenal PRLR signaling (Suppl. Fig. S3). *Head-dipping behavior* showed significant effects of sex (F(1,71)=17.53, p<0.0001) and stress (F(1,71)=18.28, p<0.0001), together with a significant sex × genotype × stress interaction (F(1,71)=5.604, p=0.0206). Control female *Prlr fl/fl* mice performed significantly more head dips than chronically stressed female *Prlr fl/fl* mice (p=0.0002), control female *Prlr* AdrKO mice (p=0.0186) and control male *Prlr fl/fl* mice (p=0.0003) (Fig. 5B). Taken together, these results indicate that adrenal PRLR signaling contributes to the regulation of exploratory and risk-assessment behaviors, with particularly clear effects in females. The behavioral similarities between unstressed *Prlr* AdrKO females and chronically stressed control females suggest that adrenal PRLR signaling may help maintain normal behavioral responses to potentially threatening environments.

The ***forced swimming test*** (FST) (Fig. 5C) was used to assess behavioral coping strategies in response to an acute, inescapable stressor. Swimming is an active coping response, whereas immobility reflects a shift toward a less active response. *Swimming time* was significantly affected by genotype (F(1,69)=33.23, p<0.0001) and chronic stress (F(1,69)=36.52, p<0.0001), with a significant genotype × stress interaction (F(1,69)=18.50, p<0.0001) and a sex × genotype × stress interaction (F(1,69)=5.428, p=0.0227). Both female and male control *Prlr fl/fl* mice spent significantly more time swimming than their chronically stressed, genotype-matched counterparts (females, p<0.0001; males, p=0.0101) and their unstressed *Prlr* AdrKO counterparts (females, p<0.0001; males, p=0.0023). These findings suggest that adrenocortical *Prlr* deletion and chronic stress both reduce active behavioral coping in response to an acute challenge. Consistent with the swimming results, *immobility time* was significantly affected by genotype (F(1,69)=30.59, p<0.0001) and chronic stress (F(1,69)=31.89, p<0.0001), with a significant genotype × stress interaction (F(1,69)=18.47, p< 0.0001) and sex × genotype × stress interaction (F(1,69)=4.884, p=0.0304). Control female *Prlr fl/fl* mice exhibited significantly less immobility than chronically stressed female *Prlr fl/fl* mice and unstressed female *Prlr* AdrKO mice (both p<0.001). Similarly, control male *Prlr fl/fl* mice displayed less immobility than chronically stressed male *Prlr fl/fl* mice (p=0.0090) and unstressed male *Prlr* AdrKO mice (p=0.0015). The reciprocal changes in swimming and immobility reinforce the conclusion that chronic stress and adrenal *Prlr* deletion shift behavioral responses toward less active coping in both sexes. In the ***novel object recognition test***, unstressed male *Prlr fl/fl* mice spent a significantly higher percentage of time exploring the objects than unstressed female *Prlr fl/fl* mice (p=0.0374), chronically stressed male *Prlr fl/fl* mice (p=0.0346), and unstressed male *Prlr* AdrKO mice (p=0.0286). However, no significant differences in the discrimination index were observed between groups (Suppl. Fig. S4A). The other tests performed (***open field***, ***sucrose preference***) did not show relevant differences in *Prlr* AdrKO mice of both sexes compared to *Prlr fl/fl* (Suppl. Fig. S4).

Overall, adrenocortical PRLR signaling appears to contribute to the regulation of anxiety-related exploration and behavioral coping under stressful conditions. Its deletion produces changes in EPM behavior that are particularly evident in females, while in the FST it is associated with reduced swimming and increased immobility in both sexes. The overlap between the effects of *Prlr* deletion and chronic stress suggests that adrenal PRLR signaling participates in adaptive responses to stress, selectively altering anxiety-related exploration and stress-coping behavior, without producing generalized locomotor, cognitive or hedonic deficits.

## Discussion

The adrenal cortex is a central effector of the stress response, yet the endocrine signals that establish its sexually dimorphic physiology remain incompletely defined. Here, we identify PRL as a previously unrecognized regulator of adrenal function that acts within steroidogenic cells to foster precursor availability for steroid biosynthesis and regulate the endocrine response to stress. By combining tissue-specific genetics, transcriptomics, endocrine analyses and behavioral phenotyping we demonstrate that local PRLR signaling is required to maintain sex differences in adrenal gland size, sustain a transcriptional program targeted to enhance precursors delivery for steroidogenesis and maximize glucocorticoid production during acute stress. These findings highlight the adrenal cortex as a critical peripheral site through which PRL coordinates the regulation of reproductive and stress physiology. Although PRL has long been recognized as an important regulator of gene expression in mammary gland, liver and pancreatic β-cells (12, 16, 17), its ability to drive transcriptional programs in endocrine tissues outside the reproductive axis has remained poorly appreciated. Our findings therefore extend the physiological repertoire of PRL beyond its classical roles and suggest that PRLR signaling contributes to the maintenance of sex- and organ-specific transcriptional programs.

The strong reduction of STAT5 phosphorylation following *Prlr* deletion identifies JAK2-STAT5 as the principal signaling pathway mediating PRL action in the adrenal cortex *in vivo*. By contrast, ERK1/2 activity, although sexually dimorphic, remained unaffected by receptor deletion, indicating that basal MAPK signaling is mostly regulated independently of PRLR. These observations are consistent with studies in other tissues in which STAT5 mediates the long-term transcriptional effects of PRL, whereas ERK activation is more context dependent (12). An important question emerging from our work is how STAT5 integrates with the transcriptional network controlling adrenocortical function. SF-1 (NR5A1), cAMP-responsive transcription factors and chromatin-remodeling complexes have all been implicated in establishing steroidogenic cell states (18–21). It is tempting to speculate that PRL-dependent STAT5 signaling cooperates with these factors to reinforce transcriptional programs which have special relevance in the female sex. In fact, expression of constitutively active STAT5b has been shown to feminize gene expression profiles in mouse liver (22). Testing this hypothesis through chromatin occupancy analyses and single-cell multiomic approaches represents an important direction for future studies. The female-selective reduction in adrenal mass provides additional insight into the trophic functions of PRL. This phenotype occurred without detectable alterations in cortical zonation and proliferative index, suggesting that PRL regulates tissue homeostasis through mechanisms distinct from developmental patterning or constitutive proliferation. In other PRLR-responsive organs, PRL influences cell survival, metabolism, differentiation and tissue remodeling (3, 12, 17), any of which could contribute to the modest but highly reproducible reduction in adrenal size observed here. Future studies integrating lineage tracing, quantitative morphometry and spatial transcriptomics will be required to investigate the cellular basis of this phenotype in higher detail.

An important outcome of our study is the demonstration that adrenal PRLR signaling supports female-specific cholesterol handling and mitochondrial steroidogenic capacity. In female *Prlr* AdrKO mice, downregulation of PRLR signaling is accompanied by reduced expression of genes involved in cholesterol uptake, mitochondrial cholesterol import and electron transfer, suggesting impaired cholesterol utilization and reduced capacity to sustain steroidogenic flux. Conversely, male adrenals largely compensate for PRLR deletion through increased SREBP2-driven cholesterol synthesis and uptake. Importantly, ACTH/cAMP signaling, terminal steroidogenic enzymes and steroid efflux transporters remain largely unaffected, arguing against defects in ACTH sensing, steroidogenic enzyme abundance or steroid export as primary explanations for the female phenotype. Collectively, these results identify a sexually dimorphic role for PRLR signaling in coordinating cholesterol availability and mitochondrial steroidogenic support, providing a molecular basis for the impaired corticosterone response observed in *Prlr* AdrKO mice. In fact, despite normal ACTH responses, those animals exhibited a markedly attenuated corticosterone response to acute restraint stress, demonstrating that PRL enhances adrenal responsiveness downstream of pituitary activation. This finding provides direct genetic evidence that PRL acts locally within the adrenal cortex to facilitate glucocorticoid production during physiological stress. Previous pharmacological studies suggested that PRL can modulate adrenal steroidogenesis (23–25), but whether this represented a physiological mechanism remained uncertain. Our work establishes that local PRLR signaling constitutes an intrinsic component of adrenal stress adaptation. PRL has long been recognized as a stress-responsive hormone in both rodents and humans, although its physiological role in stress adaptation remains incompletely understood. In rodents, a wide variety of physical and psychological stressors (including restraint, immobilization, ether exposure, social conflict and novelty) rapidly stimulate pituitary PRL secretion, often within minutes of stress onset (26, 27). Repeated exposure to the same stressor results in habituation of the PRL response (28), suggesting that this hormone participates in adaptive neuroendocrine responses rather than simply reflecting activation of the hypothalamic-pituitary axis. Beyond serving as a biomarker of stress, experimental evidence indicates that PRL actively modulates stress physiology by acting on multiple brain regions (29), where it promotes STAT5 signaling, influences dopaminergic circuits and may exert anxiolytic, antidepressant, gastroprotective and immunomodulatory effects (29–31). In humans, acute physical and psychological stressors, including surgery, exercise, hypoglycemia and standardized laboratory paradigms such as the Trier Social Stress Test, can also increase circulating PRL concentrations (32–35), although the magnitude and reproducibility of this response are more variable than in rodents, reflecting differences in sex, menstrual status, stress intensity and individual coping strategies. Consequently, PRL is generally considered an ancillary component of the endocrine stress response rather than a canonical HPA-axis hormone. Nevertheless, accumulating evidence supports the concept that PRL contributes to stress adaptation by integrating neuroendocrine, metabolic and immune responses and dysregulation of PRL signaling has been implicated in stress-related neuropsychiatric disorders (36). Our findings further extend this concept by identifying the adrenal cortex itself as a physiologically relevant target of PRL signaling during stress, supporting a model in which PRL not only responds to stressful stimuli but also directly modulates peripheral endocrine mechanisms involved in the stress response (37). Interestingly, while adrenal gland size reduction was only observed in females, impaired corticosterone responses were observed in both sexes. These findings suggest that the relationship between PRLR signaling intensity and adrenal function is nonlinear and that PRL may regulate common steroidogenic processes that become limiting only under conditions of high ACTH stimulation.

The behavioral consequences of adrenal PRLR deletion further support a functional role for peripheral PRL signaling in stress adaptation. In the forced swimming test, unstressed *Prlr* AdrKO mice of both sexes displayed reduced swimming and increased immobility, resembling chronically stressed controls and suggesting a shift toward passive coping under basal conditions. The limited additional effect of chronic stress in mutant mice may therefore reflect an occlusion effect rather than enhanced resilience, suggesting that *Prlr* deletion in the adrenal cortex shifts behavior toward passive coping under basal conditions. In the elevated plus maze, the effects were more evident in females. Unstressed female *Prlr* AdrKO mice showed reduced open-arm exploration and head dipping, while chronic stress increased stretch-attend postures, indicating altered exploratory and risk-assessment behavior. These findings are consistent with the stronger female dependence on adrenal PRLR-STAT5 signaling, although a floor effect in males cannot be excluded, given the low exploratory levels in control animals. The absence of significant differences in locomotor activity, discrimination index and sucrose-preference argues against generalized locomotor, cognitive or hedonic deficits. Although behavioral phenotypes inevitably reflect interactions between central and peripheral systems, our data indicate that endocrine defects originating exclusively within the adrenal cortex are sufficient to modify adaptive behavioral responses. Overall, these findings reinforce the concept that peripheral endocrine organs participate actively in regulating stress-related behavior (38). More broadly, our findings suggest a model in which PRL functions as an endocrine integrator linking reproductive state with stress adaptation. Circulating PRL rises dramatically during pregnancy and lactation, physiological conditions characterized by profound remodeling of HPA axis activity and altered stress responsiveness (39). The present work raises the possibility that part of these adaptations occurs through direct actions of PRL on the adrenal cortex. This concept may also have clinical relevance. Hyperprolactinemia, dopamine agonist therapy and disorders exhibiting altered PRL secretion have traditionally been viewed through the lens of reproductive endocrinology; however, our data suggest that these conditions may also influence adrenal physiology and stress responsiveness through previously unrecognized peripheral mechanisms.

Several limitations of our study should be acknowledged. The *Cyp11b2*-Cre driver achieves progressive but incomplete recombination in the adrenal cortex, likely resulting in an underestimation of PRLR function. In addition, the molecular mechanisms downstream of STAT5 remain to be elucidated and the present study does not distinguish direct transcriptional targets from secondary regulatory effects. Finally, although our behavioral and endocrine analyses establish a physiological role for adrenal PRL signaling, determining its importance during pregnancy, aging and chronic stress-related diseases will require dedicated studies.

In summary, we have identified PRL as a key regulator of adrenal hormone production and stress adaptation. Rather than acting exclusively through central neuroendocrine circuits, PRL directly remodels adrenal transcriptional programs and enhances glucocorticoid output during stress. Our findings expand the physiological landscape of PRL signaling and reveal an unexpected mechanism through which reproductive and stress endocrine axes are integrated. More generally, they illustrate how tissue-specific actions of pleiotropic hormones contribute to the emergence of sex differences in endocrine physiology.

## Methods

### Sex as a biological variable

Our study characterized endocrine and behavioral parameters in age-matched *Prlr* AdrKO and control (*Prlr fl/fl*) mice of both sexes. Primary outcome measures were compared between sexes and differences are reported in the text.

### Generation of the Prlr AdrKO mouse model

All animals (in the C57BL/6J background) were group-housed and bred in a dedicated husbandry specific pathogen-free (SPF) facility with 12 hours (h)/12 h light-dark cycles, had *ad libitum* access to food and water, and were checked daily. Their health status was routinely checked to maintain SPF grade.

*Prlr fl/fl* mice were previously described (10). They were crossed with a *Cyp11b2*-Cre mouse line in which Cre-eGFP is inserted within the *Cyp11b2* locus (exon 9) downstream of the stop codon located in the 3’ untranslated region (3’ UTR) of the gene, after an Internal Ribosome Entry Site (IRES) sequence (9). Heterozygous offspring from those matings were then crossed to *Prlr fl*/*fl* mice, generating mice that were homozygous for *Prlr fl*/*fl*, and either expressed Cre specifically in the ZG of the adrenal cortex (*Prlr* AdrKO), or did not express Cre (Cre-negative; controls). Since ZG cells migrate centripetally in the adrenal cortex to become ZF cells (9, 11), by 7-9 weeks of age recombination is achieved in about 80% of adrenocortical cells in this model (9 and Fig. 1C).

### RNA isolation, dosage, quality assessment and DNase treatment

Total mRNA from adrenal gland and other tissues of male and female *Prlr* AdrKO or control mice was isolated according to the Chomczynski method with minor modifications, as previously described (7). RNA concentration was determined by a NanoDrop 2000 instrument (Thermo Fisher Scientific) and its integrity was checked by running an aliquot of each sample on a denaturing 1% agarose gel stained with ethidium bromide. RNA samples to be used for RNAseq experiments were quantified and quality assessed by and Agilent 2100 Bioanalyzer (Agilent Technologies). For both reverse transcription quantitative polymerase chain reaction (RT-qPCR) and RNAseq experiments, RNA samples were subjected to DNase treatment using the DNA-free DNA Removal kit (#AM1906, Invitrogen) according to the manufacturer’s instructions.

### Reverse transcription - quantitative polymerase chain reaction

A total of 500 ng of total RNA was reverse transcribed using the Superscript IV Reverse Transcriptase (#18090010 Invitrogen). RT-qPCR was performed using the SYBR Green I dye assay on a LightCycler 480 (Roche Applied Science) instrument using TATA-binding protein (*Tbp*) as a reference transcript. Primer sequences used were as follows: Cre recombinase 5’-TGTCCGTTTGCCGGTCGTGG-3’ (forward) and 5’-CAGACCGCGCGCCTGAAGAT-3’ (reverse); *Prlr* extracellular domain 5’-ATAAAAGGATTTGATACTCATCTGCTAGAG-3’ (forward) and *Prlr* intracellular domain (long isoform) 5’-TGTCATCCACTTCCAAGAACTCC-3’ (reverse). The Relative Expression Software Tool (REST) (40) was used for the statistical analysis of RT-qPCR results.

### Protein extraction from adrenal glands and immunoblotting

Protein extracts from adrenal gland tissues were prepared at 4°C using either a phosphoprotein-preserving lysis buffer [1% Triton X-100, 20 mM Tris-HCl (pH 7.6), 150 mM NaCl, 5 mM Na₃VO₄, 1 mM phenylmethylsulfonyl fluoride (PMSF), 30 mM β-glycerophosphate, 10 mM NaF, and protease inhibitor cocktail (Calbiochem)] for the analysis of phosphorylated protein residues, or RIPA buffer [150 mM NaCl, 1% Nonidet P-40, 0.5% sodium deoxycholate, 0.1% SDS, and 50 mM Tris-HCl (pH 7.4), supplemented with protease inhibitor cocktail] for GFP protein detection. Tissue samples were homogenized using the FastPrep-24 Classic bead-beating grinder and lysis system (MP Biomedicals) for 60 s at a speed setting of 6.0. Lysates were centrifuged at 18,000 × g for 5 min at 4°C, and the resulting supernatants were collected. Protein concentration was determined using the DC Protein Assay Kit I (Bio-Rad, Cat. No. 5000111). For the analysis of phosphorylated protein residues, an aliquot of each lysate was used for protein quantification, whereas the remaining extract was immediately mixed with Laemmli sample buffer and incubated at 100°C for 5 min in a dry-bath incubator to preserve protein phosphorylation. For GFP detection, clarified RIPA extracts were maintained as native lysates following quantification, and Laemmli sample buffer was added only to the amount of extract required for SDS-PAGE immediately prior to denaturation and gel loading. Equal amounts of protein (35 μg) were separated by SDS–polyacrylamide gel electrophoresis (SDS-PAGE) and transferred onto nitrocellulose membranes. Immunoblotting was performed using specific antibodies and protein detection was achieved using a chemiluminescence-based system (ECL Plus, GE Healthcare) according to the manufacturer’s instructions. Primary antibodies used were rabbit monoclonal anti pSTAT5 (Y694) (D47E7) (Cell Signaling Technology, #4322S), rabbit monoclonal anti total STAT5 (D206Y) (Cell Signaling Technology, #94205S), rabbit polyclonal anti p-p44/42 MAPK (Erk1/2) (Thr202/Tyr204) (Cell Signaling Technology #9101S), rabbit polyclonal anti p44/42 MAPK (Erk1/2) 9102S, rabbit polyclonal anti GFP (Abcam, #6556) and mouse monoclonal anti β-tubulin (Sigma-Aldrich, #T4026). Densitometry was performed on scanned immunoblot images using the ImageJ (http://imagej.nih.gov/ij/) gel analysis tool. The gel analysis tool was used to obtain the absolute intensity (AI) for each phospho-STAT5 and phospho-ERK1/2 band and corresponding control STAT5 or ERK1/2 band, respectively. Relative intensity for each experimental band was calculated by normalizing the experimental AI to the corresponding control AI.

### In situ mRNA analysis

*In situ* mRNA analysis was performed using the RNAscope assay (ACD, Bio-Techne). For RNAscope experiments, FFPE sections from *Prlr* AdrKO and *Prlr fl/fl* adrenal glands were used. RNAscope for mouse *Prlr* was performed according to the manufacturer’s instructions using the RNAscope 2.5 HD Detection Reagents-RED kit (ACD, Bio-Techne; Cat. No. 322360). In brief, slides were heated for 1 h at 60°C and deparaffinized prior to target retrieval according to the manufacturer’s instructions. Slides were incubated with hydrogen peroxide for 10 min at room temperature, then immersed in the pre-heated 1x Target Retrieval solution for 15 min and washed with Milli-Q water, rinsed in fresh 100% ethanol, and air-dried. RNAscope® Protease Plus solution was applied to the slides, which were then incubated for 30 min at 40°C. The hybridization was performed against the mouse *Prlr* probe (RNAscope Probe-Mm-Prlr, Cat. No. 430791, NM_011169.5, target region [bp] 636–1640) or the negative control probe (RNAscope negative control probe-DapB, Cat. No. 310043, EF191515, target region [bp] 414–862) for 2 h at 40°C. The amplification steps (AMP1–AMP6) were performed according to the manufacturer’s instructions. Signal detection was performed by adding Fast RED substrate to each slide for 10 min at room temperature. The slides were then counterstained with 50% haematoxylin for 2 min at room temperature and mounted.

### Histology and immunohistochemistry (IHC)

Histology: adrenal glands were collected, fixed in formalin, embedded in paraffin and sectioned at a thickness of 5 µm. Tissue sections were mounted on glass slides and stained with hematoxylin and eosin. Briefly, sections were deparaffinized in xylene, rehydrated through graded ethanol to distilled water, stained with Harris hematoxylin (Diapath #C0283) for 3 min, washed with 70% ethanol containing 1% hydrochloric acid for 1 min to eliminate excess background staining, blued in 0.08% ammonia solution for 1 min, counterstained with 0.2% eosin Y (VWR #10047003) for 10 s, dehydrated through graded ethanol, cleared in xylene and mounted with glass coverslips.

IHC: adrenal glands were carefully dissected to remove surrounding adipose tissue, embedded in OCT compound, snap-frozen on dry ice, and stored at −20°C. Tissue sections (10 µm) were obtained using a Leica CM3050S cryostat (Leica Microsystems), mounted onto Superfrost Plus slides, and stored at −20°C until use.

For immunofluorescence, sections were thawed, air-dried for 10 min at room temperature, rehydrated in PBS for 5 min and fixed in 4% paraformaldehyde (PFA) for 10 min. For Ki67 staining, autofluorescence was quenched using TrueBlack 1× solution for 10 min at 4°C. Sections were permeabilized with 0.1% Triton X-100 in PBS for 15 min (Dab2 and Ki67). Nonspecific binding was blocked for 1 h at room temperature using target-specific solutions: 5% BSA and 10% normal donkey serum (NDS) in PBS with 0.1% Triton X-100 for Cyp11b1; 2% BSA and 10% normal goat serum (NGS) in PBS with 0.05% Tween-20 for Ki67; or 10% NGS in PBS with 0.1% Triton X-100 for Dab2. Sections were incubated overnight at 4°C with the following primary antibodies: mouse anti-Cyp11b1 (1:200, provided by C. E. Gomez-Sanchez), anti-Dab2 (1:1,600, Cell Signaling Technology, D709T), and anti-Ki67 (1:500, Abcam, ab15580). Primary antibodies were diluted in the following primary antibody incubation buffers: 1% NDS in PBS with 0.1% Triton X-100 for Dab2; PBS with 0.1% Triton X-100 for Cyp11b1; and 2% BSA in PBS with 0.05% Tween-20 for Ki67, respectively. Secondary antibodies were incubated for 1 h at room temperature at a 1:500 dilution: goat anti-rabbit Alexa Fluor 594 in 3% NGS/PBS with 0.05% Triton X-100 for Dab2; donkey anti-sheep Alexa Fluor 594 in PBS with 0.1% Triton X-100 for Cyp11b1; and goat anti-rabbit Alexa Fluor in 2% BSA/PBS with 0.05% Tween-20 for Ki67. Nuclei were counterstained with DAPI (1:5,000) and whole-slide images were acquired using an Olympus Slideview VS200 scanner at 20X magnification.

For immunostaining on paraffin sections, adrenal glands were fixed in 4% PFA for 3 h at room temperature and paraffin-embedded. Sections (5 µm) were cut using a microtome, deparaffinized and rehydrated. Antigen retrieval was performed in 10 mM citrate buffer (pH 6.0) at 100–106 °C for 20 min. Sections were then permeabilized in TBS 1X containing 0.025% Triton X-100 (2 × 5 min) and blocked for 1 h at room temperature in TBS 1X supplemented with 1% BSA and 10% normal goat serum (NGS). Sections were incubated with the primary anti-AKR1C1 antibody (1:1000; GeneTex, GTX105620) for 1 h at room temperature. Endogenous peroxidase activity was quenched using 0.3% hydrogen peroxide for 15 min, followed by incubation with the Dako EnVision+ System-HRP-labelled polymer anti-rabbit secondary reagent (K4003) for 30 min. Immunoreactivity was visualized using Dako Liquid DAB+ Substrate Chromogen System (K3468) for 8 min, followed by hematoxylin counterstaining, dehydration, xylene clearing and permanent mounting. Whole-slide images were acquired as described before for immunofluorescence samples.

Ki67 labeling index (LI) and nuclear density were assessed using the QuPath software (version 0.7.0) (41). Three adrenal glands for each genotype and sex were analyzed and five (Ki67 LI) or six (nuclear density) regions of interest (ROIs) were randomly selected for measurement within the adrenal cortex of each gland. The number of nuclei was determined in each ROI and normalized to the corresponding tissue area. Nuclear density was expressed as nuclei/mm².

### RNAseq and data analysis

Total RNAs were rRNA depleted using the RiboZero kit (Illumina). Libraries were prepared according to the manufacturer’s protocol (Illumina) and sequenced on a Novaseq 50M instrument at 2×150 bp paired reads. Reads were processed with the fastp tool in the Galaxy platform (42) and mapped on the mouse genome (version mm10) using STAR. DEGs between the different sample categories were identified with DESeq2. Gene Set Enrichment Analysis (GSEA) (43) was performed using the following gene sets:

- STAT5 generic (44);

- *Mc2r, Mrap, Gnas, Adcy1, Adcy3, Adcy6, Pde4d, Prkar1a, Prkar2a, Prkaca, Prkacb, Creb1, Star* for ACTH/cAMP;

- *Ldlr, Scarb1, Lipe, Plin2, Soat1, Lipa, Npc1, Npc2, Star, Vdac1, Vdac2, Tspo, Tomm40, Tomm22, Hspa5, Acbd3, Atad3a, Slc25a3, Acsl4, Fads2* for adrenal cholesterol uptake, mobilization and cholesterol delivery;

- *Fdx1, Fdxr, Nnt, Idh2, Me3, Mthfd2l, Txn2, Txnrd2, Prdx3, Prdx5, Gpx1, Gpx4, Gsr, Sod2, Glrx2, Gclc, Gclm, Gss* for adrenal mitochondrial steroidogenic electron transfer/NADPH redox;

- *Hmgcs1, Hmgcr, Mvk, Pmvk, Mvd, Idi1, Fdps, Fdft1, Sqle, Lss, Cyp51, Sc5d, Dhcr7* for SREBP2 target genes involved in cholesterol biosynthesis.

### Restraint acute stress

Restraint stress exposure consisted of placing the mice within a ventilated 50 ml Falcon tube for 30 minutes. Immediately after completion of the stress protocol, animals were euthanized and weighed. Blood was collected from the arteries of the thoracic cavity. Adrenal glands were carefully dissected, weighed, and either snap-frozen in liquid nitrogen for subsequent RNA and protein extraction or processed for histological analyses. Unstressed control mice remained in their home cage for the duration of the experiment.

### Hormone measurements

Immediately after collection, blood samples were transferred into precooled EDTA-containing tubes (final concentration 2 mg/mL blood) and kept on ice for a maximum of 30 min prior to processing. To minimize peptide degradation, aprotinin was added to the samples at a final concentration of 1,000 KIU/ml of blood. Samples were centrifuged at 1000 rcf for 15 min at 4°C to separate plasma. The collected plasma was immediately aliquoted and stored at -80°C until analysis. For ACTH measurements, plasma samples underwent only one freeze-thaw cycle and were analyzed upon first use, without repeated freezing and thawing. ACTH levels were measured using the Mouse/Rat ACTH SimpleStep ELISA Kit (Abcam #ab263880), according to the manufacturer’s instructions. Plasma corticosterone levels were measured using the Corticosterone Competitive ELISA KIT (Invitrogen #EIACORT) according to the manufacturer’s instructions. Plasma prolactin concentrations were measured using a home-made ultrasensitive ELISA, as previously reported (45).

### Animals

Mice were housed in same-sex, same-genotype pairs under controlled environmental conditions (20-21 °C, 55-65% relative humidity, 12 h light/dark cycle with lights on at 07:00 h) with *ad libitum* access to water and food. For each experiment, animals were randomly assigned to the experimental groups. Behavioral experiments were performed and analyzed under blinded conditions. Behavioral data were acquired using the Observer 3.0 software (Noldus, The Netherlands).

### Sex-specific protocol to induce chronic stress

Given the sex-specific differences in stress susceptibility and social behavior, female mice were exposed to a social crowding stress (SCS) protocol, whereas male mice underwent chronic social defeat stress (CSDS), as previously described (14, 15). Both stress paradigms were conducted for 15 consecutive days (Fig. 5A).

SCS: for the female stress protocol, 6-week-old C57BL/6 experimental females were pair-housed under low-aggression familiar conditions prior to stress exposure. During the SCS procedure, each experimental mouse was transferred daily to an unfamiliar cage containing 5-9 unfamiliar outbred female ICR (CD-1) mice for 1 h. During the first 30 min, direct social interaction was permitted. For the remaining 30 min, experimental mice were confined within a cylindrical wire-mesh enclosure that allowed visual, olfactory and auditory contact while preventing physical interaction. To maximize unpredictability, stress sessions were conducted at variable times and in different experimental rooms without habituation. At the end of each session, mice were returned to their home cages with their familiar cage partner. Female control mice remained pair-housed throughout the experiment and were subjected daily only to brief handling and cage transfer procedures designed to mimic the manipulation associated with stress exposure, without exposure to stress-associated environments.

CSDS: in this paradigm, 6-week-old C57BL/6 experimental males were transferred daily to the home cage of an unfamiliar aggressive outbred male ICR (CD-1) for 1 h. Mice were allowed direct physical interaction for the first 5 min, followed by 55 min of sensory exposure through a wire-mesh barrier preventing further physical contact. After each session, mice were returned to their home cages containing their familiar cage partner. Male control mice remained pair-housed and underwent the same daily handling and transfer procedures as stress-exposed animals, but without exposure to aggressor mice or the stress environment. Aggressive ICR (CD-1) males were single-housed for at least one week before the start of the experiment to establish territorial behavior. Control animals were never introduced into the rooms used for stress exposure to prevent inadvertent stress induction. Behavioral testing was performed following the completion of the stress procedures (Fig. 5A).

### Behavioral tests

Behavioral experiments were performed and analyzed under blinded conditions. Scoring of the behavioral experiments was done in blind conditions using the Observer 3.0 software (Noldus Information Technology, The Netherlands). The behavioral experiments were conducted between 10:00 a.m. and 2:30 p.m.

#### Elevated plus maze test

The elevated plus maze apparatus comprised two open (50 × 10 × 40 cm; l × w × h) and two closed arms (50 × 10 × 40 cm; l × w × h) that extended from a common central platform (10 × 10 cm). The test was performed as previously described (46). Mice were individually placed on the central platform of the maze and allowed to freely explore the apparatus for 5 min. Each 5-min session was recorded with a camera positioned above the apparatus for subsequent behavioral analysis carried out by an observer, unaware of animal treatment, using the Observer 3.0 software. The following parameters were analyzed:

- % Time spent in the open arms (% TO), calculated as (time spent in the open arms /300 s) × 100;
- % Open entries, calculated as (number of open-arm entries/total number of arm entries [open+closed]) × 100;
- Number of head dips, defined as downward movements of the head over the edge of an open arm toward the floor;
- Number of Stretch-attend postures (SAPs) defined as risk-assessment behaviors in which the mouse stretched its body forward toward an open arm while maintaining the hind paws in the central platform or a closed arm without fully entering the open arm.

#### Forced swimming test

The forced swimming test (FST) was conducted in transparent glass cylinders (13.1 cm diameter) filled with water, leaving sufficient space from the top edge to prevent mice from escaping while also preventing tail contact with the bottom of the cylinder. Water temperature was maintained between 23 °C and 26 °C throughout the experiment. At the beginning of the session, each mouse was individually placed in the water, and behavior was recorded for a total duration of 6 min using a video-tracking system. Both immobility and swimming behaviors were analyzed during the last 4 min of the session. At the end of the test, mice were gently dried with a towel and transferred to a warmed recovery cage (31–33 °C) for 15 min before being returned to their home cages. All animals were experimentally naïve to the procedure and underwent the test only once (47).

#### Novel object recognition test

The test consisted of three phases: habituation, training and test. In the habituation phase, the animals were allowed to explore an empty arena (a Plexiglas arena measuring 40 × 40 × 40 cm) for 5 min. Twenty-four hours later, on the training trial, each mouse was individually placed into the arena containing two identical objects (A1 and A2), equidistant from each other, and allowed to explore the objects for 10 min. After 1 h, during the test phase, one copy of the familiar object (A3) and a new object (B) was placed in the same location as during the training trial. The time spent exploring each object was recorded for 5 min (48). The following parameters were analyzed:

- Percentage of discrimination index, calculated as the difference between the time spent exploring the novel and the familiar object, expressed as the percentage ratio of the total time spent exploring both objects.
- Percentage of time spent sniffing the objects (%).
- Grooming time (s), defined as the time spent performing self-grooming behaviors
- Number of rearing episodes, defined as the frequency with which the animal stood on its hind limbs.

#### Open field test

The apparatus consisted of a Plexiglas arena (40 × 40 × 40 cm), illuminated by fluorescent bulbs positioned 2 m above the apparatus (light intensity: 30 lx). The floor was cleaned between each trial to eliminate olfactory cues. Each mouse was individually placed in the arena, facing a corner, and allowed to freely explore the arena for 10 min. Locomotor activity was assessed by projecting a virtual grid dividing the arena into equally sized squares over the video recordings, and the number of line crossings (defined as the passage of the animal from one section of the grid to another with all four paws) was recorded using Observer 3.0 software (Noldus Information Technology, Wageningen, The Netherlands). Spontaneous rearing behavior was also recorded during the 10-min test period and was defined as the animal standing on its hind limbs, either unsupported (rearing) or with forepaw support against the wall of the arena (wall rearing). To evaluate thigmotaxis, the time spent in the center and in the periphery of the arena was recorded.

#### Sucrose preference test

The test was conducted over a 48-hour period using a two-bottle test, one with 2% sucrose solution and the other with water. To prevent potential location preference of drinking, the position of the bottles was changed after 24 hours. The amount of the sucrose solution or water consumed was determined by weighing the bottles. The preference for the sucrose solution was calculated as the percentage of sucrose solution ingested relative to the total amount of liquid consumed (49).

### Statistics

Mann-Whitney test, 2- and 3-way ANOVA were performed using the GraphPad Prism version 11 software. The specific test used for each comparison is reported in the figure legend and all relevant values used for statistical analysis are included in the Results. Data are plotted as box-and-whisker plots showing the mean (line within each box), lower and upper quartiles (box bounds), and minimum and maximum values (whiskers) along with individual data points. The P values reported in the text represent differences between genotype effects based on the appropriate post hoc test. Differences between means were considered significant when P was less than 0.05.

### Study approval

Animal studies were performed in accordance with the ARRIVE 2.0 guidelines and the European Community Directive 2010/63/EU. The use of the animals and the experimental protocol were approved by the local Ethics committee Ciepal Azur and by the French Ministry of Higher Education, Research and Innovation (APAFIS authorization number #41041-2023020716174778 v3) and by the Italian Ministry of Health (D.L. 26/14; project authorization n. 689/2023-PR).

## Data availability

Raw data values for all main figures and supplemental figures are provided in the Supporting Data Values file, with labeled tabs corresponding to each figure panel. Genomic data are available at the GEO repository with accession number GSE353059.

## Author contributions

C.R., V.B., V.G., B.C.F., D.R.G., V.T. and E.L. designed experiments, generated data, analyzed results, composed figures, drafted and edited the manuscript. S.B. and M.C.Z. provided reagents. C.R., V.B., M.R, M.D.T., F.A., N.D., A.M. and M.F. generated data. All authors approved the final manuscript.

## AI disclosures

The authors used OpenScientist (https://www.openscientist.io) to assist in the analysis of RNA-seq data (December 4, 2026), ChatGPT-6 (OpenAI) to improve readability and flow in the Discussion (December 5, 2026) and Biomni (http://biomni.phylo.bio) to generate the graphical abstract (December 7, 2026). The authors assume full responsibility for ensuring the integrity and accuracy of AI output presented in this article.

## Funding support

This study was supported by the ANR-25-CE14-3320-01 (PROLADRENARCHE) grant to V.G. and E.L., ANR-24-CE14-5126 (ADRENAUGURIN) JCJC grant to C.R., the PHC Dumont d’Urville n°51097RH grant to D.R.G. and E.L. and the CNRS *IIPACT* International Research Network to B.C.F. and E.L.

## Acknowledgements

We thank Celso Gomez-Sanchez for gift of the anti-CYP11B1 antibody, A. Wyatt and U. Boehm for their help in importing the *Prlr fl/fl* mice in our laboratory.

## Notes

**Conflict-of-interest statement**: The authors have declared that no conflict of interest exists

### Competing Interest Statement

The authors have declared no competing interest.

