## Supplementary Figures for "Adrenal prolactin signaling regulates sex-specific endocrine and behavioral responses to stress in mice"

### Legend to Supplementary Figures.

**Figure S1. *Prlr* expression in different brain regions in *fl/fl* (grey) and *Prlr* AdrKO (orange) mice of both sexes.**

**Figure S2. Gene expression in adrenal glands of *Prlr fl/fl* and *Prlr* AdrKO mice of both sexes. (A)** GSEA analysis of genes involved in ACTH sensing and cAMP effectors in female (left) and male (right) *Prlr fl/fl* and *Prlr* AdrKO mice. Family-Wise Error Rate (FWER) significance levels are indicated for each graph. **(B)** Steroidogenic genes expression iCPM) in female *Prlr fl/fl* (pink histograms), female *Prlr* AdrKO (dark pink histograms), male *Prlr fl/fl* (pale blue histograms), male *Prlr* AdrKO (dark blue histograms).

**Figure S3. Supplementary EPM data.** Left, percentage of open arms entries. Right, number of stretch-attend postures. $n$=9-11 per group, 3-way ANOVA.

**Figure S4. Behavioral tests after sex-specific chronic stress in *fl/fl* and *Prlr* AdrKO mice. (A)** Novel object recognition test. From left to right: grooming time, number of rearings, percentage of time sniffing, Discrimination Index**. (B)** Open field test. From left to right: centre time, side time, number of rearings, number of wall rearings. **(C)** Number of crossings. **(D)** Percentage of sucrose intake. $n$=5-10 per group, 3-way ANOVA. Tukey post hoc multiple comparison significance values are indicated only when significant.

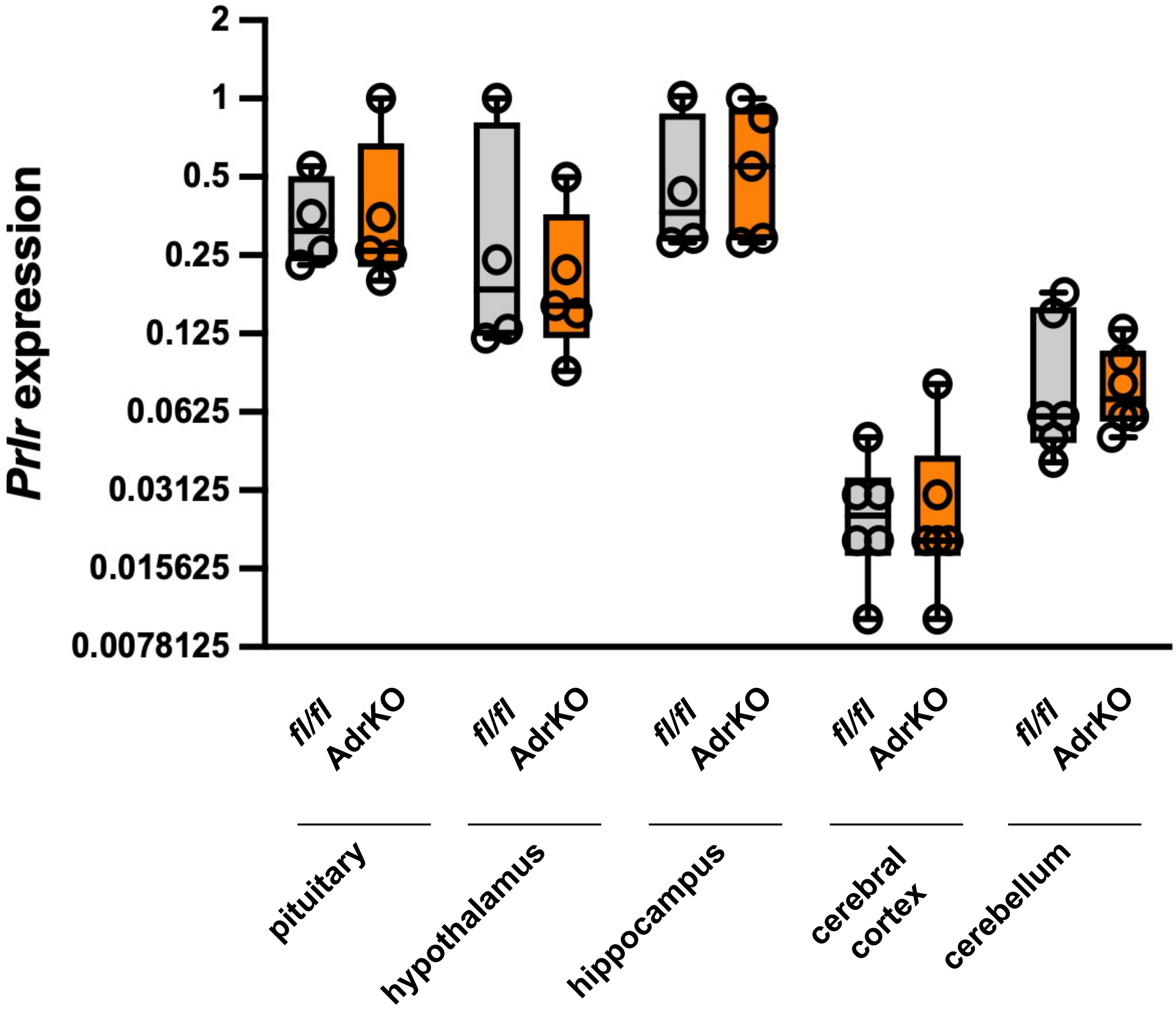

*Prlr* expression
2
1
0.5
0.25
0.125
0.0625
0.03125
0.015625
0.0078125
*fl/fl*
AdrKO
*fl/fl*
AdrKO
*fl/fl*
AdrKO
*fl/fl*
AdrKO
*fl/fl*
AdrKO
pituitary
hypothalamus
hippocampus
cerebral cortex
cerebellum

**A**

**female *Prlr fl/fl vs.* female *Prlr* AdrKO**

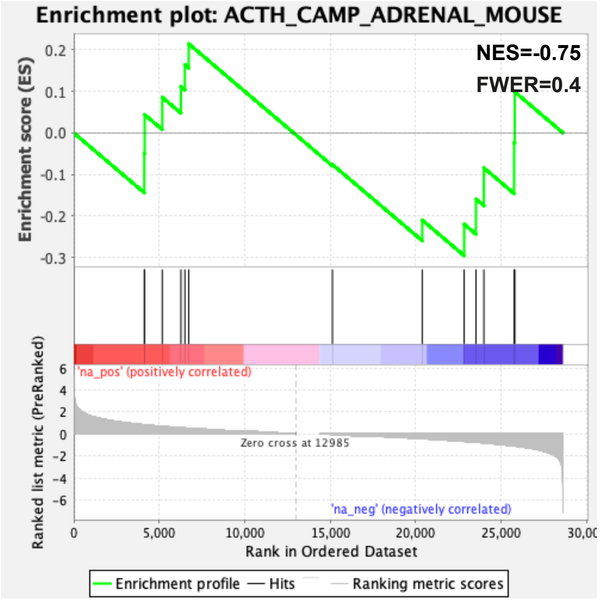


**male *Prlr fl/fl vs.* male *Prlr* AdrKO**

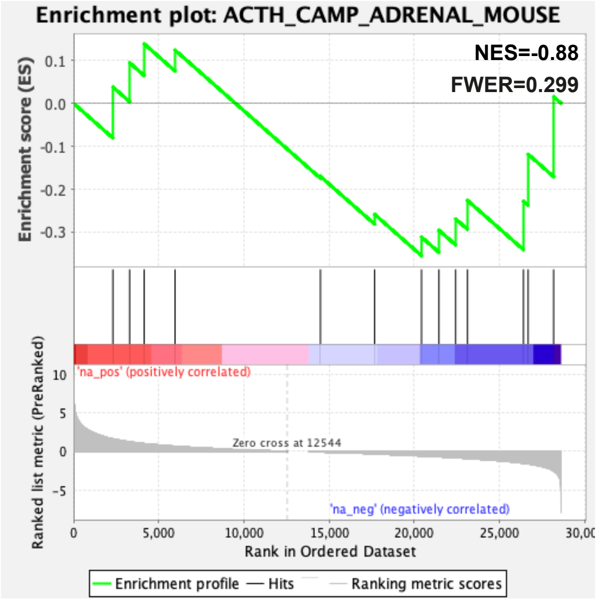


**B**

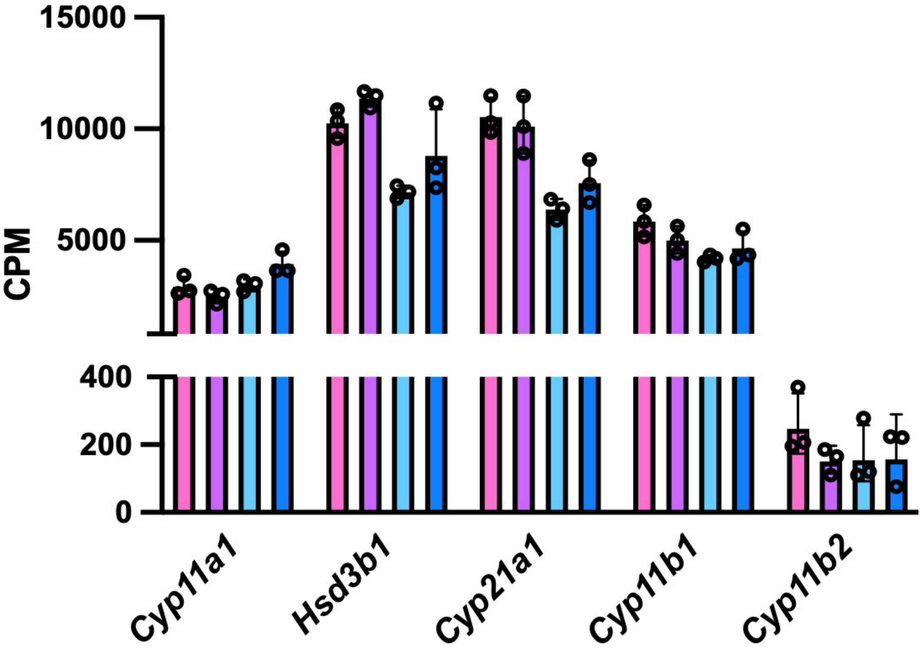

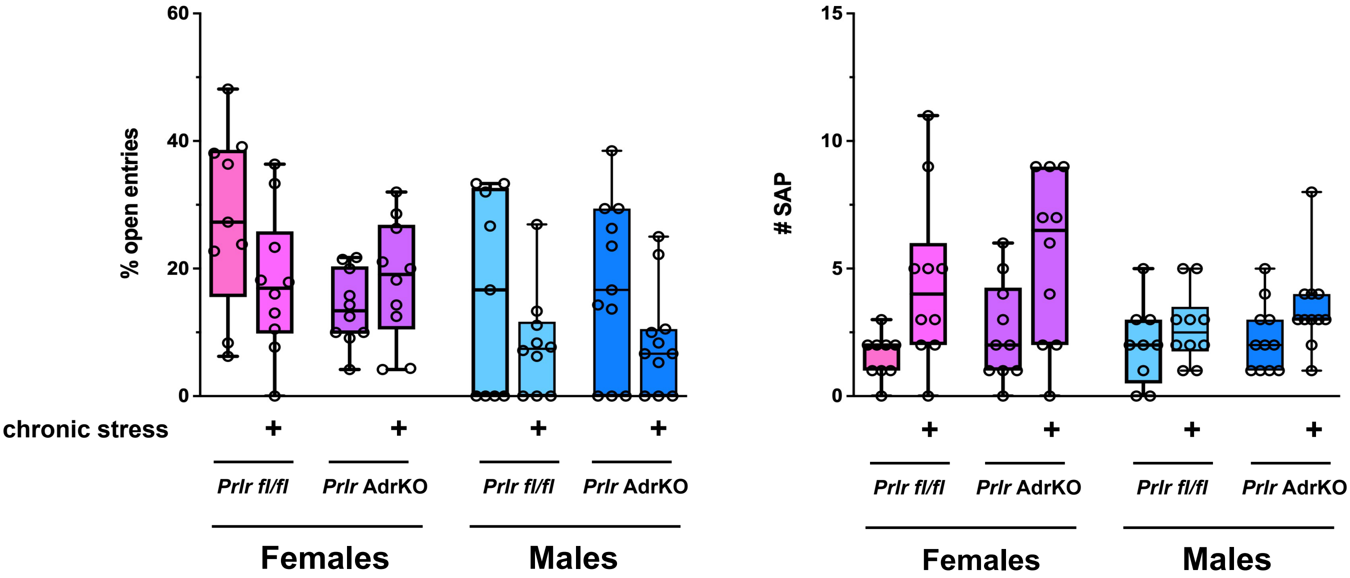

% open entries
60
40
20
0
chronic stress
+
+
+
+
Prlr fl/fl
Prlr AdrKO
Prlr fl/fl
Prlr AdrKO
Females
Males
### SAP
15
10
5
0
+
+
+
+
Prlr fl/fl
Prlr AdrKO
Prlr fl/fl
Prlr AdrKO
Females
Males

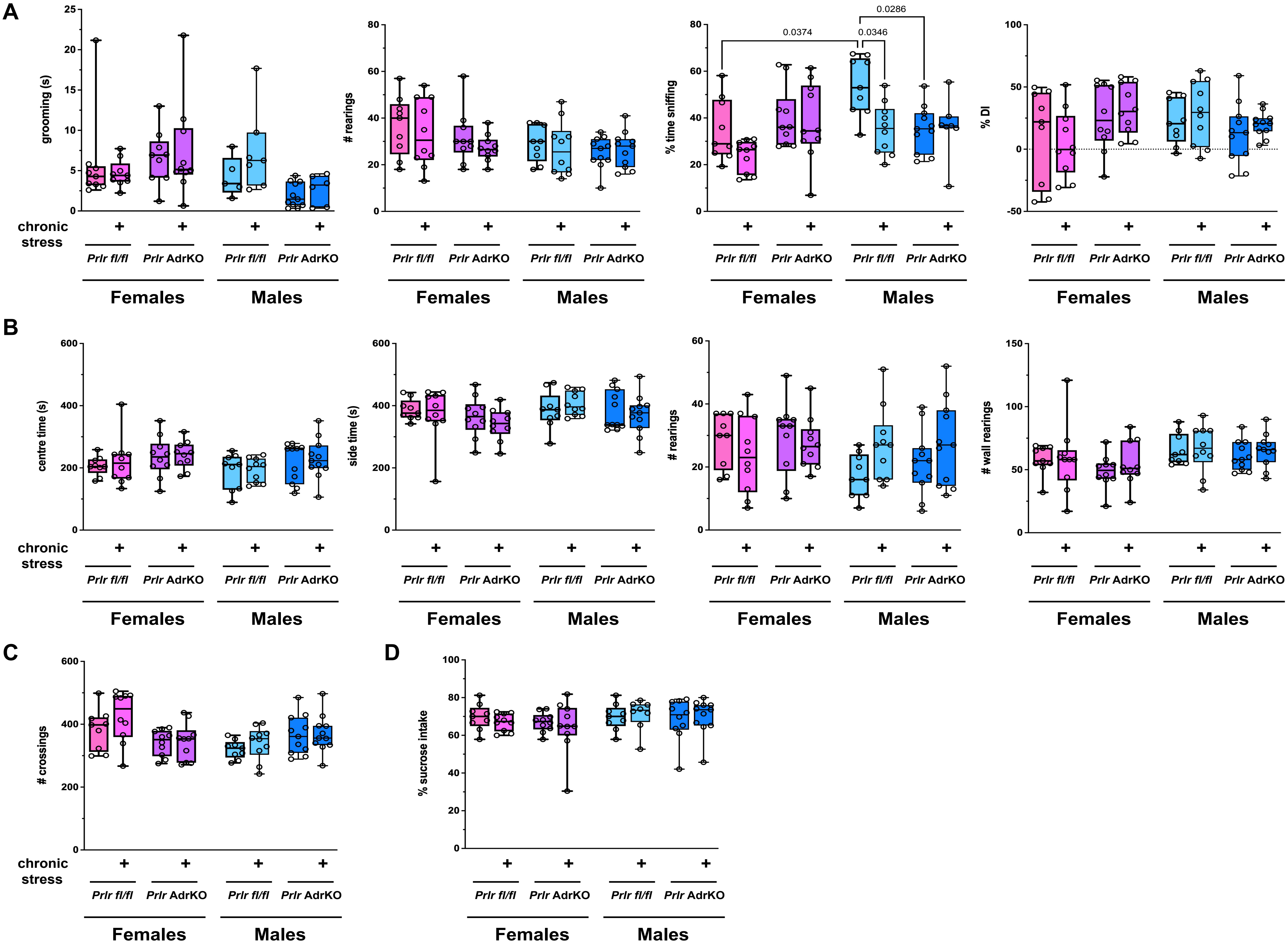

A
grooming (s)
25
20
15
10
5
0
### rearings
80
60
40
20
0
% time sniffing
80
60
40
20
0
0.0374
0.0346
0.0286
% DI
100
50
0
-50
chronic stress
+ + + +
+ + + +
+ + + +
+ + + +
*Prlr fl/fl* *Prlr* AdrKO *Prlr fl/fl* *Prlr* AdrKO
*Prlr fl/fl* *Prlr* AdrKO *Prlr fl/fl* *Prlr* AdrKO
*Prlr fl/fl* *Prlr* AdrKO *Prlr fl/fl* *Prlr* AdrKO
*Prlr fl/fl* *Prlr* AdrKO *Prlr fl/fl* *Prlr* AdrKO
Females Males
Females Males
Females Males
Females Males
B
centre time (s)
600
400
200
0
side time (s)
600
400
200
0
### rearings
60
40
20
0
### wall rearings
150
100
50
0
chronic stress
+ + + +
+ + + +
+ + + +
+ + + +
*Prlr fl/fl* *Prlr* AdrKO *Prlr fl/fl* *Prlr* AdrKO
*Prlr fl/fl* *Prlr* AdrKO *Prlr fl/fl* *Prlr* AdrKO
*Prlr fl/fl* *Prlr* AdrKO *Prlr fl/fl* *Prlr* AdrKO
*Prlr fl/fl* *Prlr* AdrKO *Prlr fl/fl* *Prlr* AdrKO
Females Males
Females Males
Females Males
Females Males
C
### crossings
600
400
200
0
chronic stress
+ + + +
*Prlr fl/fl* *Prlr* AdrKO *Prlr fl/fl* *Prlr* AdrKO
Females Males
D
% sucrose intake
100
80
60
40
20
0
+ + + +
*Prlr fl/fl* *Prlr* AdrKO *Prlr fl/fl* *Prlr* AdrKO
Females Males
